# Single-molecule tandem repeat profiling with TRIDENT reveals inverted-repeat asymmetry and within-sample diversity in complete HSV-1 genomes

**DOI:** 10.64898/2026.12.07.772033

**Authors:** Alejandro Ortigas-Vasquez, Chris D. Bowen, Daniel W. Renner, Anton Bankevich, Moriah L. Szpara

**Affiliations:** Departments of Biology, and the Huck Institutes of the Life Sciences, Pennsylvania State University, University Park, Pennsylvania 16802, USA; Biochemistry and Molecular Biology, and the Huck Institutes of the Life Sciences, Pennsylvania State University, University Park, Pennsylvania 16802, USA

**Keywords:** Tandem repeats, hidden Markov Models, herpes simplex virus, intrasample, diversity, T2T, PacBio HiFi

## Abstract

Tandem repeats are among the most variable features of DNA genomes, yet the lack of repeat genotyping tools compatible with non-diploid organisms makes their exploration impractical in microbial systems like human herpes simplex virus type 1 (HSV-1). To address this gap, we developed TRIDENT, a profile hidden Markov model-based tool that deconvolutes multi-motif repeat architectures across thousands of individual reads and reconstructs within-sample repeat population structures without assumptions of ploidy. TRIDENT recovered expected repeat architectures and allele frequencies from synthetic mixtures of known composition, and reproduced manually curated repeat population structures in Marek’s disease virus (R² > 0.996). We then assessed tandem repeat variation genome-wide across five strains of HSV-1 subjected to deep (>1,000x) whole-genome PacBio HiFi sequencing. In addition to enabling a revised catalog of 28 HSV-1 tandem repeat loci that incorporates two previously unreported repeat sets, TRIDENT revealed strain-specific repeat architectures that alter the number of CTCF-binding sites and G-quadruplex-forming sequences associated with a given locus. Within-sample diversity was extensive, with several loci showing multiple co-existing repeat alleles in at least one strain. Additionally, the two inverted copies of one repeat locus differed in architecture in all five strains, and in diversity in four of them, contradicting the assumption that structurally repeated regions in herpesvirus genomes are identical. TRIDENT also resolved differences at five repeat loci between two HSV-1 strains with near-identical short-read assemblies but distinct virulence phenotypes. TRIDENT brings repeat variation within reach of comparative genomics in microbes and other non-diploid biological systems.

## Introduction

Tandem repeats are among the most variable features of DNA genomes, and this variation is being increasingly acknowledged as an important driver of phenotypic diversity across a wide range of organisms (1–4). Despite their relevance, tandem repeats have until recently remained largely inaccessible due to the limitations of short reads, which rarely span the entire repeat array. With the advent of long-read sequencing, this barrier has mostly been removed; however, access to flexible tandem repeat genotyping tools that are broadly applicable across biological systems remains limited (5–7). Notably, the vast majority of available tools were designed with diploid organisms in mind, and as such are typically restricted to reporting two alleles per repeat locus while treating minority reads as noise (8–10). Moreover, the few existing tools that do extend to minority reads are either incompatible with complex multi-motif repeat loci or quantify read-level heterogeneity as a per-allele instability score without actually dissecting variant architectures (11, 12). Together, these limitations leave repeat variation effectively inaccessible in polyploid organisms and in biological systems where the number of distinct alleles present is not known a priori (i.e., unknown ploidy).

One such system is herpes simplex virus type 1 (HSV-1), an alphaherpesvirus that infects over 70% of the world’s population and exhibits a wide range of clinical presentations and disease severities, from recurrent cold sores to blindness and encephalitis (13, 14). While this diversity of outcomes has been linked to both host and viral genetic factors, HSV-1 tandem repeats have long been suspected to contribute to phenotypic differences between viral strains (15–17). More than 20 such loci have been cataloged across coding and non-coding regions to date, with early molecular characterizations demonstrating high inter-strain variability and establishing them as hotspots for both intra- and inter-molecular homologous recombination (18, 19). Resolving this variation at the nucleotide level, however, is complicated by two features inherent to this system. First, HSV-1 tandem repeat loci can involve multiple repeating motifs, leading to complex patterns of variation that cannot be comprehensively described by length differences or instability scores alone (20–22). Second, HSV-1 infections exist as diverse collectives of viral genomes that may even involve more than one strain (i.e., mixed infections), such that the number of distinct alleles present at a given locus cannot be assumed in advance (23, 24). As a result, detecting and characterizing tandem repeat variation in herpesvirus long-read datasets remains a heavily manual process, and a major bottleneck that is becoming increasingly evident as newer, higher-throughput sequencing systems become available (25–27).

In the present study, we set out to perform comprehensive characterizations of HSV-1 tandem repeat loci across five strains subjected to deep (>1,000x) PacBio HiFi whole-genome sequencing. For this purpose, we developed TRIDENT (Tandem Repeat Intrasample Diversity Estimation and Normalization Tool), a profile hidden Markov model-based tool that deconvolutes multi-motif repeat architectures across thousands of individual reads and reconstructs within-sample repeat population structures without assumptions of ploidy. While assembling complete HSV-1 genomes from long reads represents an ongoing challenge due to its complex structure, here we developed a specialized *de novo* assembly workflow that enables existing long-read assemblers to produce genome-scale and gapless contigs of HSV-1. Together, these approaches allowed us to revise the existing catalog of HSV-1 tandem repeat loci and resolve repeat architectures that varied markedly across the five sequenced strains. We find that the two genomic copies of one repeat locus differ in architecture in every strain examined, indicating that the structurally repeated regions of the HSV-1 genome are not identical, and we resolve repeat-based variation between two strains previously found to be nearly identical by short-read approaches despite exhibiting distinct virulence phenotypes (28). In addition to highlighting tandem repeats as potentially important contributors to HSV-1 phenotypic diversity, these methods establish the foundation for routine generation of complete, repeat-resolved herpesvirus references.

## Results

### TRIDENT reconstructs repeat allele populations from individual reads

TRIDENT takes as input a BAM file of sequencing reads aligned to a reference, together with user-defined repeat motifs and locus coordinates (Fig. 1A). For each locus it aligns the flanking sequences against every read spanning that locus and extracts the repeat-containing subsequence from reads passing flank-alignment and minimum-overlap thresholds (Fig. 1B). Each subsequence is then decoded with a locus-specific profile hidden Markov model (pHMM) built from the supplied motifs, and a Viterbi algorithm returns the maximum-likelihood motif pattern for each read together with a quality score derived from the proportion of matched path positions (Fig. 1C). Identical patterns are clustered across all retained reads to reconstruct the within-sample repeat population structure, ranked by relative frequency (Fig. 1D). Output is tabular at the read, pattern and variant levels, with a graphical summary at the variant level.

**Figure 1:**
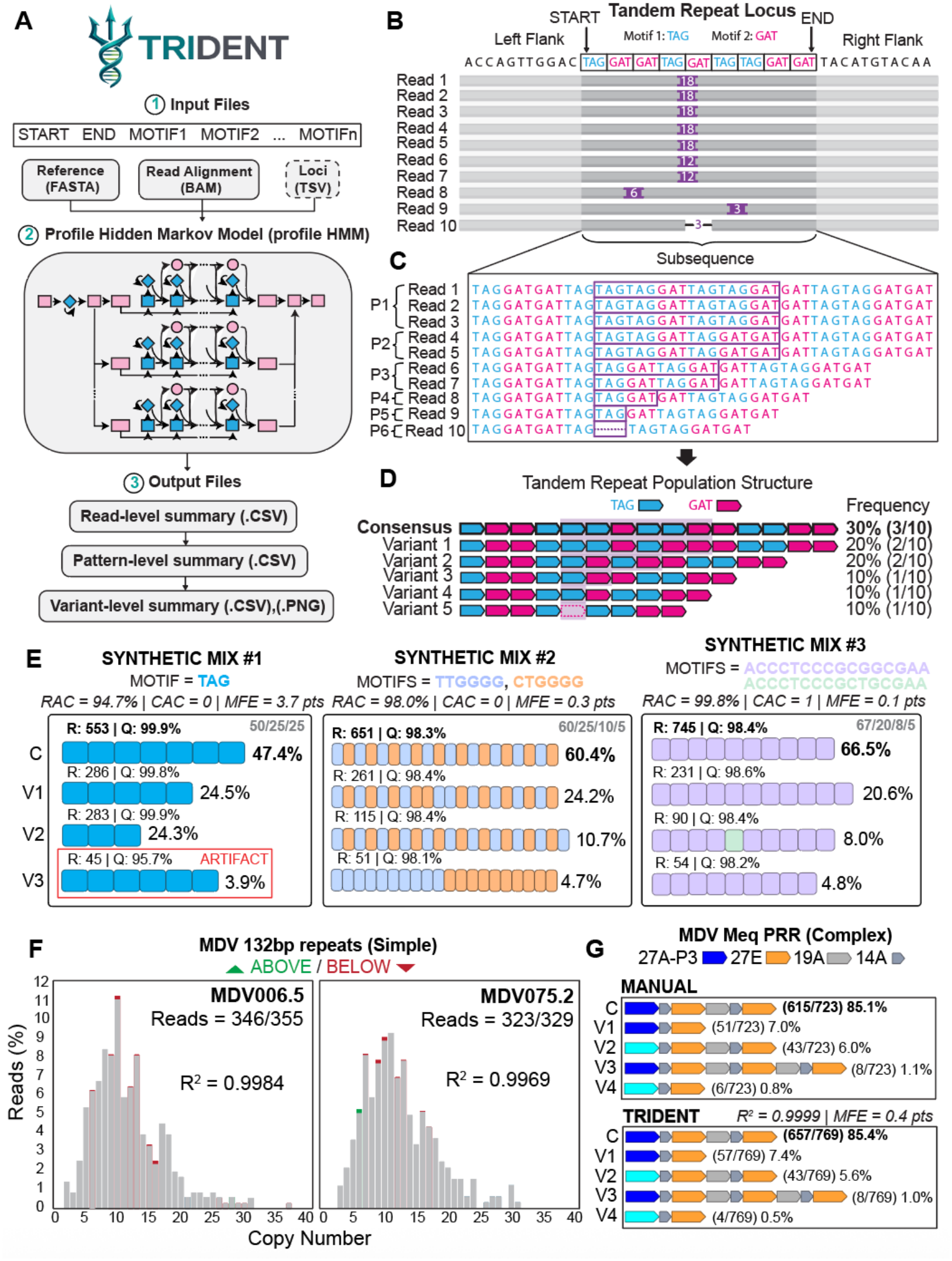
TRIDENT workflow and benchmarking against synthetic mixtures and experimental data. (A) TRIDENT takes as input a BAM file of sequencing reads aligned to a FASTA reference, along with a list of user-defined repeat motifs and locus coordinates (as a TSV file for multi-locus analyses). (B) For each repeat locus, TRIDENT performs local alignments of the left and right flanking sequences against each individual read spanning that locus. (C) Reads passing flank-alignment and minimum-overlap thresholds have their repeat-containing subsequence extracted and decoded using a locus-specific profile HMM; a Viterbi algorithm identifies the maximum-likelihood motif pattern for each read, and a quality score is derived from the proportion of matched path positions. (D) Patterns are clustered by identity (P1-P6) across all retained reads to reconstruct the within-sample tandem repeat population structure, ranked by relative frequency. TRIDENT outputs both tabular (read-level, pattern-level, and variant-level CSVs) and graphical (PNG) summaries for each locus. (E) Benchmarking against synthetic read mixtures of pooled haplotypes at the proportions shown in grey. R = supporting reads; Q = mean pattern quality score; percentage values denote recovered frequency. RAC = Reads Assigned Correctly (%); CAC = Cross-Allele Contamination (# Reads); MFE = Maximum Frequency Error (% pts) (see Methods for details). (F) Benchmarking against an experimentally characterized locus of simple composition: the Marek’s disease virus 132-bp repeats at both genomic instances (MDV006.5 and MDV075.2). Grey bars give the manually curated copy number distribution; green and red marks denote copy numbers at which TRIDENT estimates were above and below manual counts, respectively. (G) Benchmarking against an experimentally characterized locus of complex composition: the Marek’s disease virus Meq proline-rich region (Meq-PRR) by manual curation (top) and TRIDENT (bottom), with motifs color-coded as indicated and read counts and frequencies shown for the consensus allele and each variant.

We benchmarked TRIDENT for accuracy against synthetic read mixtures of known composition and experimental data with manually curated ground truth, and for computational performance across input size and thread count (Methods). In three synthetic mixtures, TRIDENT assigned 94.7–99.8% of reads to their haplotype of origin and recovered allele frequencies to within 3.7 percentage points at worst and 0.1 at best, with accuracy increasing with motif and array length (Fig. 1E). Mixture 2 was constructed so that three of its four haplotypes carried an identical number of motifs and differed only in motif arrangement; TRIDENT resolved all three and recovered their frequencies to within 0.4 percentage points, a distinction inaccessible to copy number alone. Cross-allele contamination was negligible: across all three mixtures, a single read was assigned to a true allele other than its own. One artifactual variant arose at 3.9% in the trinucleotide mixture, formed almost entirely by mis-parsed reads from the longest haplotype present (44 of 45 reads), and carried a markedly lower quality score (95.7%) than any true allele in that mixture (≥99.8%). Applied to experimental PacBio HiFi data from Marek’s disease virus strain CVI988/Rispens, TRIDENT reproduced manually curated population structures both at a simple 132-bp repeat locus (R² = 0.9984 and 0.9969 at its two genomic instances; Fig. 1F) and at the compositionally complex Meq proline-rich repeat locus, where it recovered all four minor variants and their frequencies (R² = 0.9999, MFE = 0.4 percentage points; Fig. 1G). Compute time scaled linearly with total input motif length (0.071 s/bp, R² = 0.994) and with the total length of repeat sequence decoded (8.9 s/Mb, R² = 0.999). Runtime for a complete 28-locus run on Strain 17 decreased near-linearly with thread count, from 103 min on a single thread to 18.5 min on eight, while peak memory remained between 2.6 and 4.0 GB.

### Terminus-to-terminus assemblies of five HSV-1 strains

Five HSV-1 strains were subjected to PacBio HiFi whole-genome sequencing (Fig. 2): Strain 17, the standard HSV-1 reference strain; McKrae, a second well-studied laboratory strain; a clinical isolate from a neonatal patient (hereafter “Neonatal”); and DAB1 and H166, two strains previously reported to differ in virulence despite near-identical short-read assemblies. The five fall across the diversity of sequenced HSV-1 isolates, with H166 and DAB1 clustering together alongside previously published short-read assemblies on a phylogenetic network of global strains (Fig. 2C). Strain 17, McKrae and Neonatal were sequenced on a Sequel II platform, H166 and DAB1 on a Sequel I. After quality control and filtering, HSV-1-specific reads numbered 66,000–319,000 per strain, with mean read lengths of 5.0–6.1 kb.

**Figure 2:**
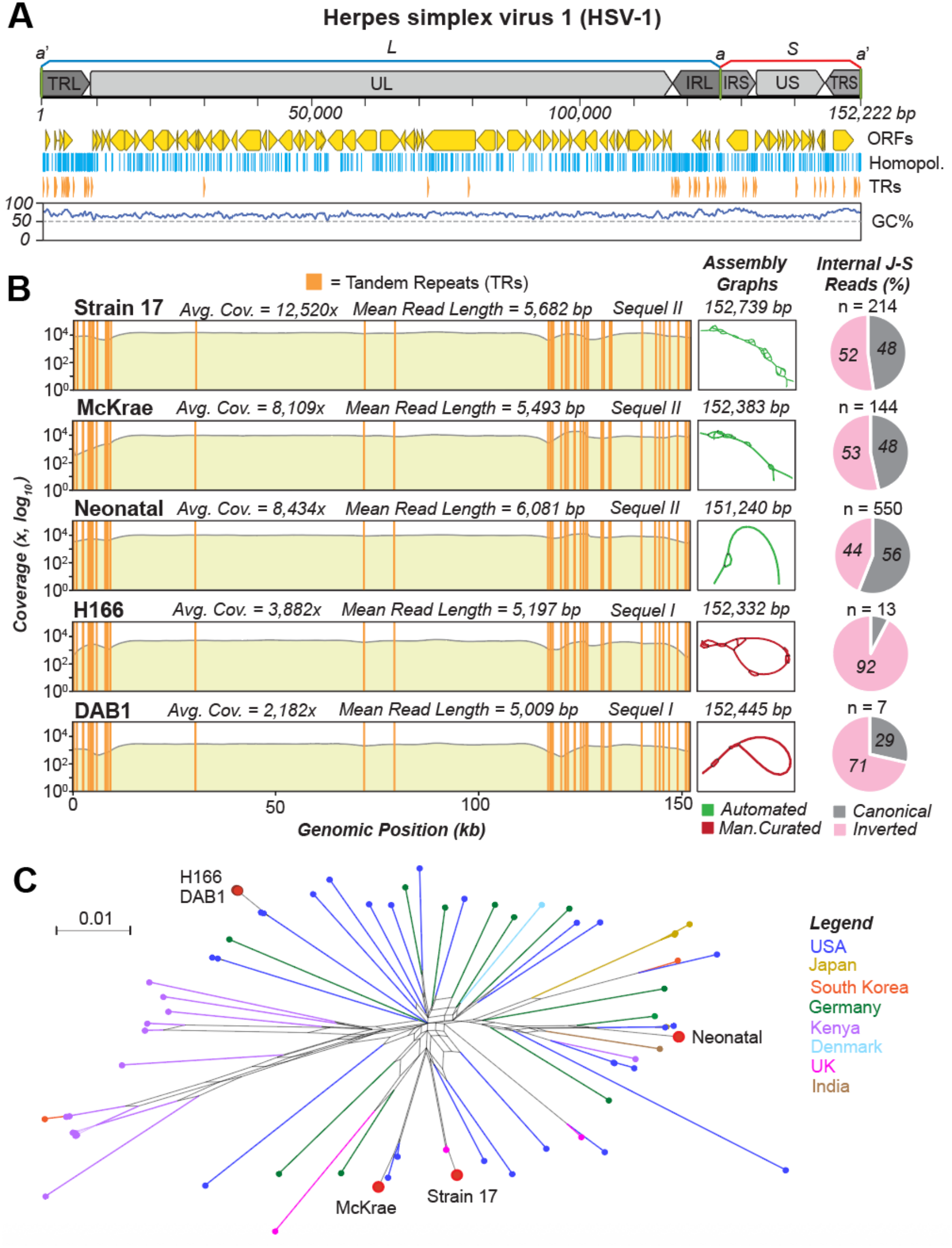
Genome architecture, sequencing coverage and terminus-to-terminus assemblies of five HSV-1 strains. (A) Genome architecture of HSV-1 based on the published short-read assembly of Strain 17 (152,222 bp; GenBank accession JN555585.1), comprising long (L) and short (S) segments, each consisting of a unique region (UL, US) bounded by inverted structural repeats (TRL and IRL; IRS and TRS), with a sequences at both genome termini (a′) and at the L–S junction (a). Tracks below show open reading frames (ORFs), homopolymer runs (Homopol.), candidate tandem repeats identified in this reference by Tandem Repeats Finder (TRs, orange) and GC content across the genome. (B) For each of the five sequenced strains, from left to right: mean coverage, mean read length and sequencing platform; read depth across the genome on a log10 scale, with candidate tandem repeat positions shaded orange; the final draft assembly length; the unitig assembly graph, shown in green where a genome-scale gapless contig was obtained by the automated workflow and in red where misassemblies required manual curation; and the proportion of internal junction-spanning (J–S) reads supporting prototype (grey) versus inverted (pink) genome configurations, with the total number of such reads recovered given as n. (C) Phylogenetic network of the five sequenced strains (red) among publicly available HSV-1 genomes, colored by country of origin. H166 and DAB1 occupy the same position on the network. Scale bar indicates 0.01 substitutions per site.

*De novo* assembly of herpesvirus genomes with Class E architectures such as HSV-1 is complicated by large inverted structural repeats, redundant termini and four genome isomers (Fig. 2A) (17). Across the five strains, reads with non-ambiguous ends mapping to terminal and internal structural repeat regions (i.e., junction-spanning reads) accounted for only 0.003–0.93% of all reads. Of the internal junction-spanning reads, 44–53% supported inverted configurations in the three Sequel II strains, rising to 71% in DAB1 and 92% in H166 (Fig. 2B). We therefore developed a specialized assembly workflow that incorporates steps such as (1) removing reads supporting non-canonical genome configurations, (2) preserving canonical junction-spanning reads during subsampling, and (3) appending distinct synthetic tags to the redundant ends of terminal reads before assembly (Methods). Using this workflow, we obtained genome-scale, gapless contigs for Strain 17, McKrae and Neonatal (Fig. 2B). Because H166 and DAB1 yielded too few junction-spanning reads at their termini and internal junctions, these strains were instead assembled using standard random subsampling. This approach also yielded single contigs; however, they were misassembled and required manual correction (Fig. 2B). Reads were remapped to each draft assembly, giving mean coverages of 2,182–12,520x spanning at least 99.96% of each genome (Fig. 2B). Following polishing of non-repetitive regions, draft assemblies ranged from 151,240 to 152,739 bp.

### A revised catalog of 28 HSV-1 tandem repeat regions

Although tandem repeats are abundant in the HSV-1 genome (Fig. 2A), past catalogs have prioritized loci showing length differences between strains (29). Following the same principle, we identified loci exhibiting period-sized indels either between assembled arrays or among reads from the same sample (see Methods). Sixteen tandem repeat sets showed this type of variation; ten are duplicated and one occurs in triplicate due to being located in structural repeat regions (TRL/IRL, IRS/TRS), giving 28 distinct genomic regions harboring tandem repeats (Fig. 3A). Two of the 16 sets were absent from previous characterizations: RLR3.5, located between RLR4 and RLR3 in TRL/IRL, and RSR2.5, located near the center of the gene encoding ICP4 in IRS/TRS; together these account for 4 of the 28 regions. One previously cataloged locus, RLR5, which consists of fully degenerate (i.e., non-identical) repeats, showed no such variation in any of the five strains; as such, its canonical repeat motif could not be determined, and it was excluded from both the final catalog and further analyses.

**Figure 3:**
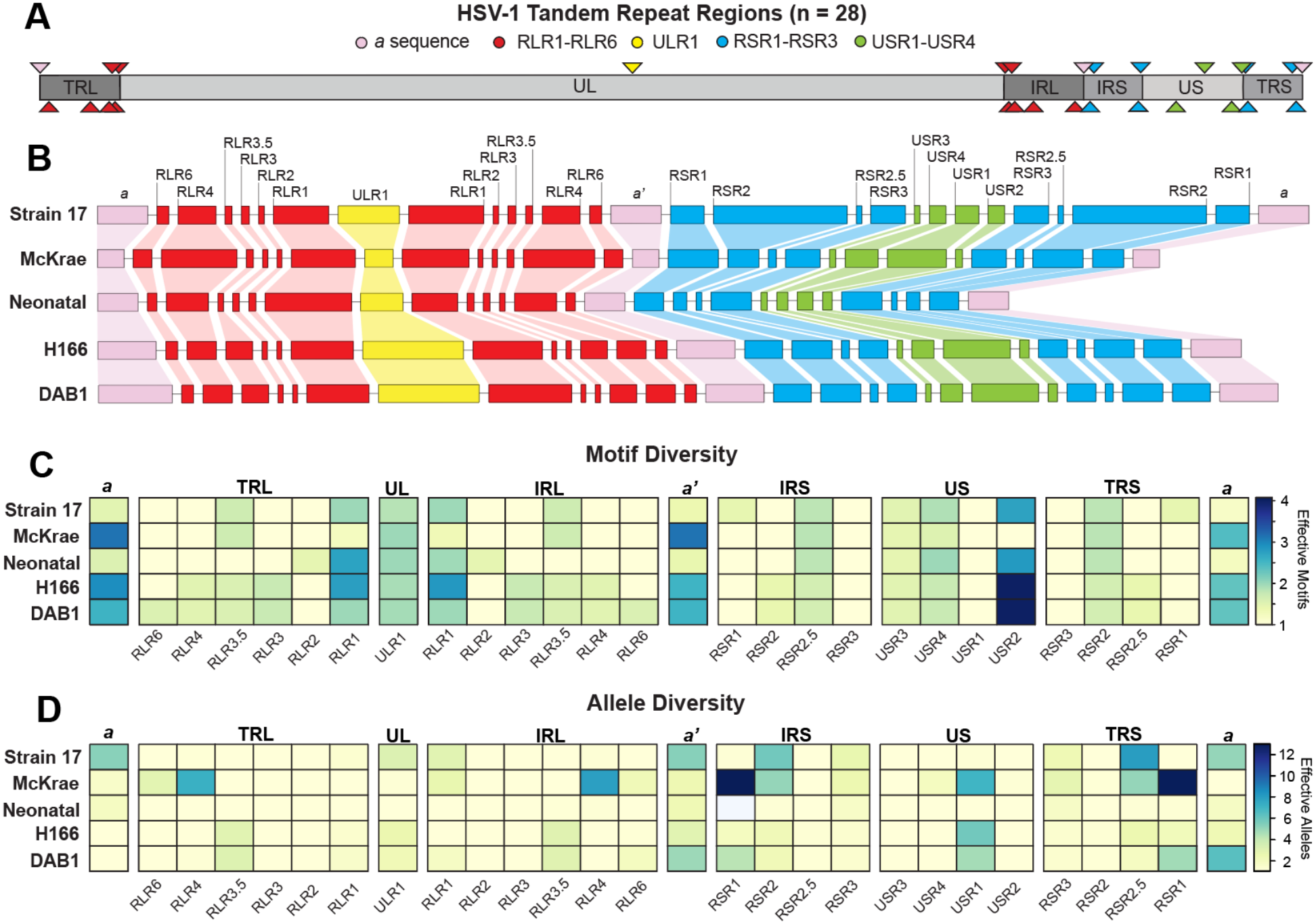
The revised catalog of 28 HSV-1 tandem repeat regions and their diversity across five strains. (A) Positions of the 28 tandem repeat regions on the HSV-1 genome, shown with the Unique Long (UL) and Unique Short (US) segments and the flanking structural repeats TRL, IRL, IRS and TRS. Each region is marked by a triangle colored by group: the a sequence (pink), the Repeat Long Reiteration Sets RLR1 to RLR6 (red), ULR1 (yellow), the Repeat Short Reiteration Sets RSR1 to RSR3 (blue), and the Unique Short Reiteration Sets USR1 to USR4 (green). (B) Position and relative size of each repeat region across the five strains. Each strain is drawn as a horizontal track with its repeat regions as colored blocks shaded by the same groups as in panel A, and ribbons connect homologous regions between adjacent strains; regions are labelled above the Strain 17 track, where a denotes the terminal copies of the a sequence and a′ the copy at the IRL/IRS junction. The combined length of all repeat arrays in each strain is given beneath the strain name and its percentage of that strain’s genome at right; these totals comprise repeat array sequence only and exclude the non-repetitive DR1, Ub and Uc segments of the a sequence. (C and D) Per-locus diversity in each strain, expressed as Hill numbers of order 1: (C) the effective number of motifs, computed over the motif composition of the consensus allele, and (D) the effective number of alleles, computed over the read frequencies of reported variants. Columns are ordered along the genome and grouped by segment, with the three instances of the a sequence shown separately; rows are strains. Color denotes the value at each locus as indicated by the scale bars at right; note that the two panels use different scales. For Neonatal, loss of the sequence separating RSR1 from RSR2 produces a single fused locus, shown as one cell spanning both columns in each of the IRS and TRS blocks; this strain therefore has 26 rather than 28 regions.

We constructed our repeat catalog iteratively, starting from a draft catalog with coordinates and motif sets derived from past cataloging efforts (18, 29–31). An initial run of TRIDENT across all 28 regions in each of the five strains identified loci with potentially inaccurate catalog entries (i.e., mean variant quality scores <99%). At these loci, TRIDENT output was used to verify repeat coordinates, revise proposed motif period sizes, identify new repeat motifs absent from the draft catalog, and assess the integrity of flanking sequences, with the catalog revised accordingly (Fig. 3A). TRIDENT-estimated consensus alleles were then incorporated into the draft assemblies using TRIDENT’s polishing mode to generate final genome sequences for each strain (see Methods). Final genome lengths ranged from 151,240 to 152,737 bp, with GC content ranging from 68.2 to 68.4%. Consensus repeat array sizes ranged from 18 to 510 bp and motif sizes from 3 to 23 bp (Fig. 3B), with 1 to 3 distinct motifs (i.e., different length) per locus and 0 to 4 alternative versions of a motif (i.e., same length, different sequence).

TRIDENT additionally estimates the diversity of each locus as entropy-based Hill numbers, expressed as effective numbers of motifs and of alleles (Fig. 3C and D). Of the 28 regions, 21 showed extensive within-sample diversity in at least one strain, defined as a consensus allele accounting for less than 90% of reads at that locus. Repeat architectures and consensus allele frequencies for individual loci are shown in Fig. 4 (TRL/IRL), Fig. 5 (IRS/TRS), Fig. 6 (ULR1 and US) and Fig. 7 (*a* sequence).

**Figure 4:**
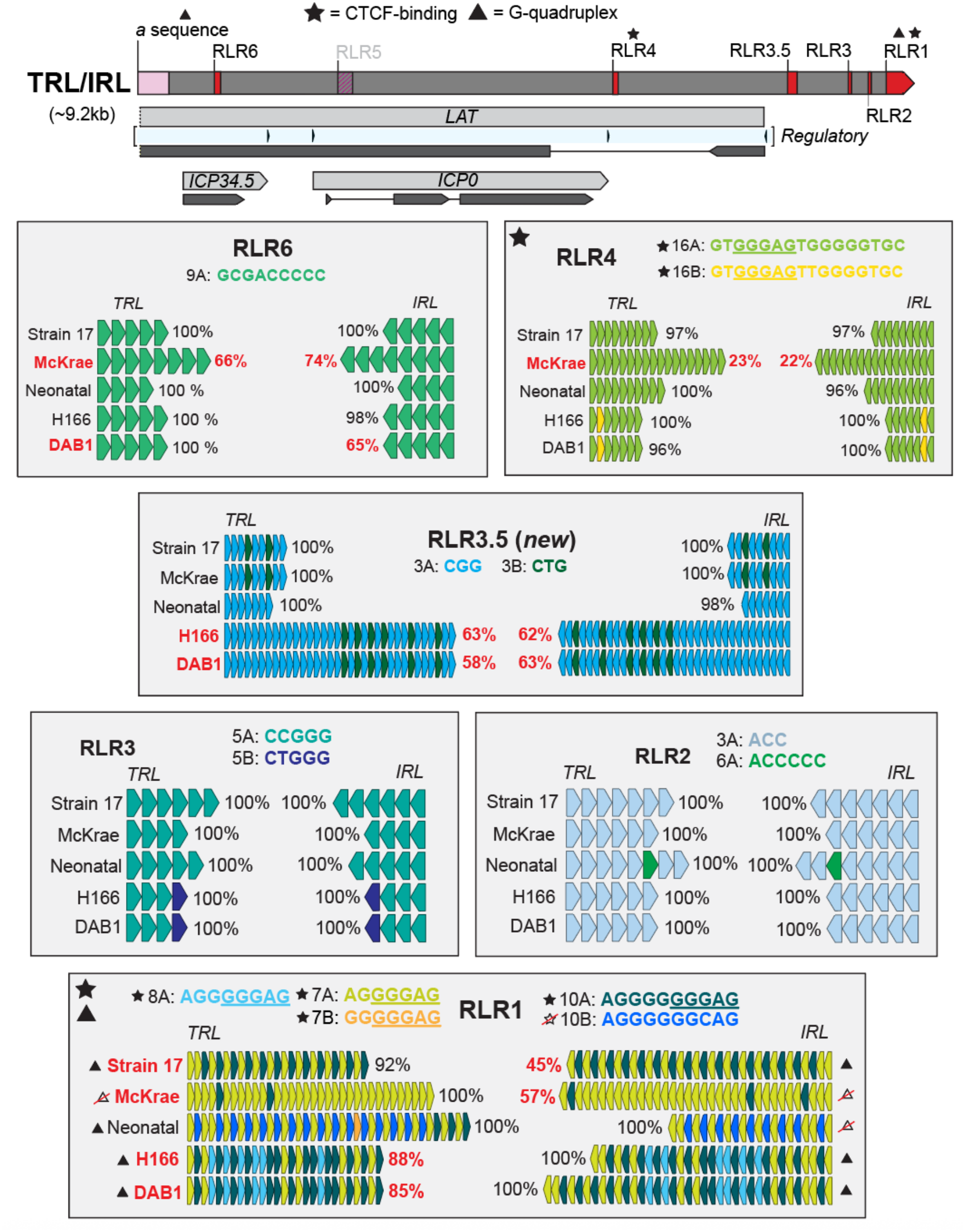
Tandem repeat variation patterns in TRL and IRL. (Top) Schematic of the Terminal Repeat Long (TRL) and Internal Repeat Long (IRL) regions of the HSV-1 genome (∼9.2 kb each), showing the positions of the a sequence, the six previously described Repeat Long Reiteration Sets (RLR1 to RLR6) and the newly identified RLR3.5, relative to the latency-associated transcript (LAT) and its regulatory region (light blue) and to the ICP34.5 and ICP0 genes; transcripts are drawn in light grey with their coding regions in dark grey. Stars mark loci whose motifs contain a CTCF-binding sub-motif and triangles those whose motifs can generate a G-quadruplex; the same symbols appear in the corner of each panel below. RLR5 (hatched, grey label) consists of fully degenerate repeats and showed no copy number variation in any of the five strains; its canonical motif could therefore not be determined and it was excluded from the final catalog and all downstream analyses. (Below) TRIDENT-derived consensus repeat architectures at RLR6, RLR4, RLR3.5, RLR3, RLR2 and RLR1, shown for the TRL and IRL instance of each locus in all five strains. Each arrow represents one motif copy, coloured by motif version and pointing in the orientation of the array, so that IRL instances are drawn inverted relative to TRL. Motif sequences are given above each panel as they appear in TRL, with CTCF-binding pentanucleotide sub-motifs underlined. A filled star beside a motif indicates that its CTCF-binding sub-motifs are intact, an open star that one of them is disrupted by substitution, and an open star struck through in red that all are disrupted. A filled triangle beside a strain name indicates that the consensus allele of that instance contains an intact G-quadruplex-forming sequence, and an open triangle struck through in red that it does not. Percentages give the proportion of reads supporting the consensus allele; values below 90%, and the names of the strains carrying them, are shown in red.

**Figure 5:**
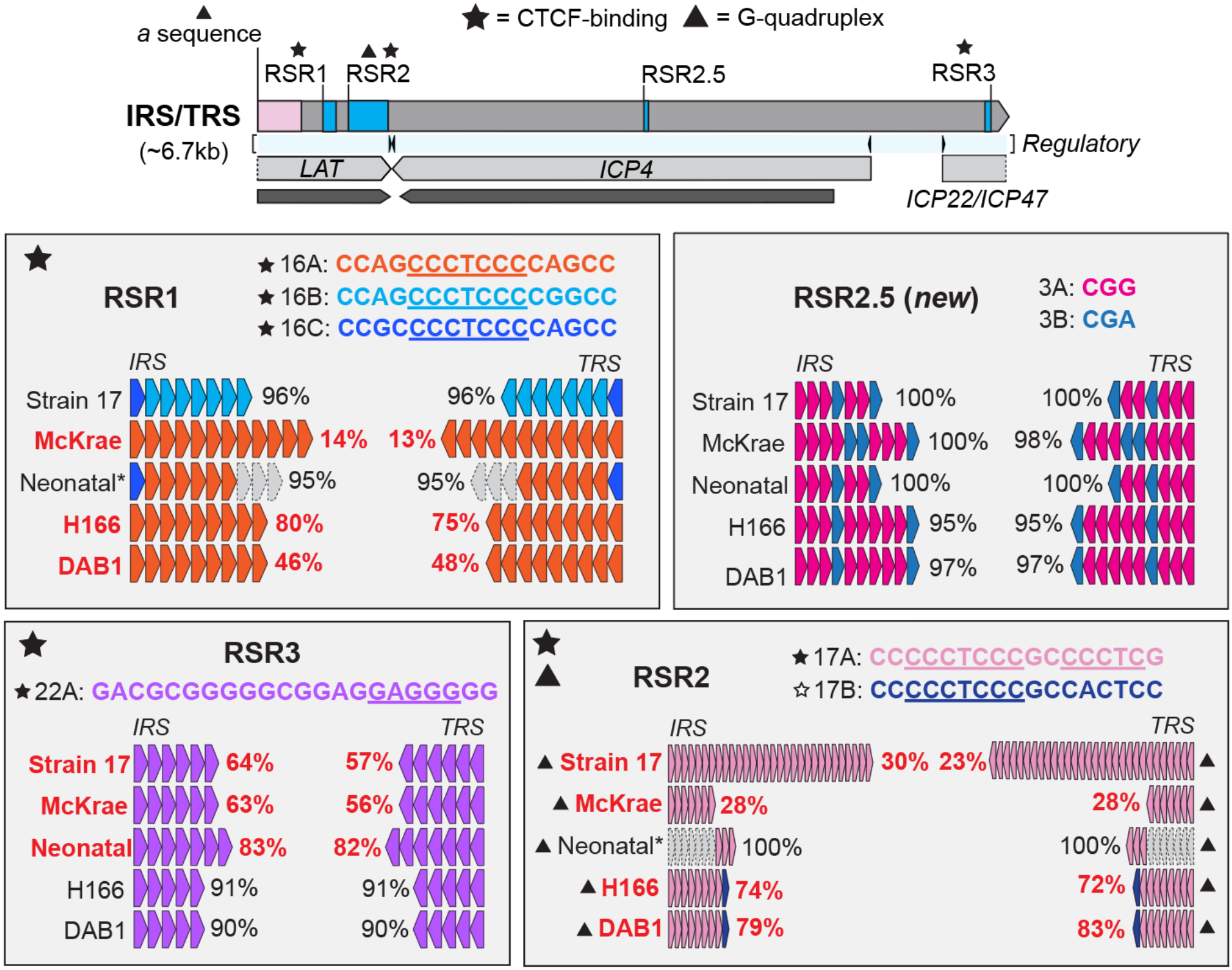
Tandem repeat variation patterns in IRS and TRS. (Top) Schematic of the Internal Repeat Short (IRS) and Terminal Repeat Short (TRS) regions of the HSV-1 genome (∼6.7 kb each), showing the positions of the a sequence and the four Repeat Short Reiteration Sets — RSR1, RSR2 and RSR3, described previously, and the newly identified RSR2.5 — relative to the second exon of the latency-associated transcript (LAT), the ICP4 gene, the ICP22/ICP47 genes and the regulatory region; transcripts are drawn in light grey with their coding regions in dark grey. Stars mark loci whose motifs contain a CTCF-binding sub-motif and triangles those whose motifs can generate a G-quadruplex; the same symbols appear in the corner of each panel below. (Below) TRIDENT-derived consensus repeat architectures at RSR1, RSR2.5, RSR3 and RSR2, shown for the IRS and TRS instance of each locus in all five strains. Each arrow represents one motif copy, colored by motif version and pointing in the orientation of the array, so that TRS instances are drawn inverted relative to IRS. Motif sequences are given above each panel as they appear in IRS, with CTCF-binding pentanucleotide sub-motifs underlined. Symbols follow the key defined in Fig. 4: a filled star denotes a motif whose CTCF-binding sub-motifs are intact, an open star one in which a sub-motif is disrupted by substitution, and filled triangles beside strain names indicate that the consensus allele of that instance contains an intact G-quadruplex-forming sequence. An asterisk marks Neonatal, in which loss of the sequence separating RSR1 from RSR2 produces a single fused locus; the fused array is drawn in both the RSR1 and RSR2 panels, with the motifs belonging to the other locus shown in grey. Percentages give the proportion of reads supporting the consensus allele; values below 90%, and the names of the strains carrying them, are shown in red.

**Figure 6:**
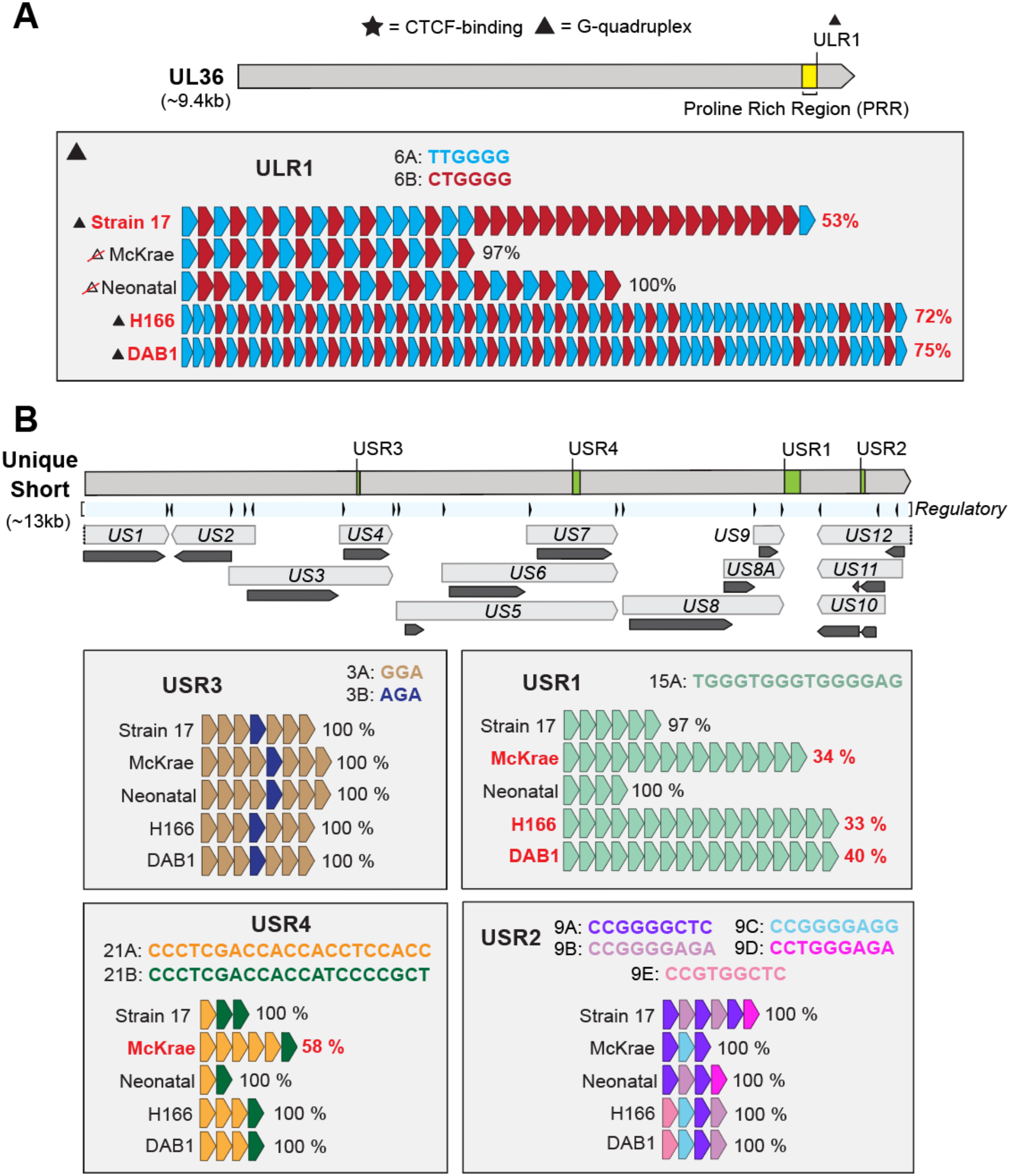
Tandem repeat variation patterns in UL and US. (A) (Top) Schematic of the UL36 gene (∼9.4 kb), showing the position of ULR1 within the proline-rich region (PRR, yellow); the triangle marks that its motifs can generate a G-quadruplex. (Bottom) TRIDENT-derived consensus repeat architectures at ULR1 in all five strains. (B) The Unique Short Reiteration Sets. (Top) Schematic of the unique short (US) region (∼13 kb), showing the positions of USR1 to USR4 (green) relative to the US1 to US12 genes and the regulatory region; transcripts are drawn in light grey with their coding regions in dark grey. (Bottom) TRIDENT-derived consensus repeat architectures at USR3, USR1, USR4 and USR2 in all five strains. Throughout, each arrow represents one motif copy, coloured by motif version, with motif sequences given above each panel. ULR1 and the four USR loci each occur once in the HSV-1 genome, so a single array is shown per strain rather than the paired instances of Figs. 4 and 5. Symbols follow the key defined in Fig. 4: a filled triangle beside a strain name indicates that the consensus allele contains an intact G-quadruplex-forming sequence and an open triangle struck through in red that it does not. None of the motifs at these loci contain a CTCF-binding sub-motif, and no stars therefore appear. Percentages give the proportion of reads supporting the consensus allele; values below 90%, and the names of the strains carrying them, are shown in red.

**Figure 7:**
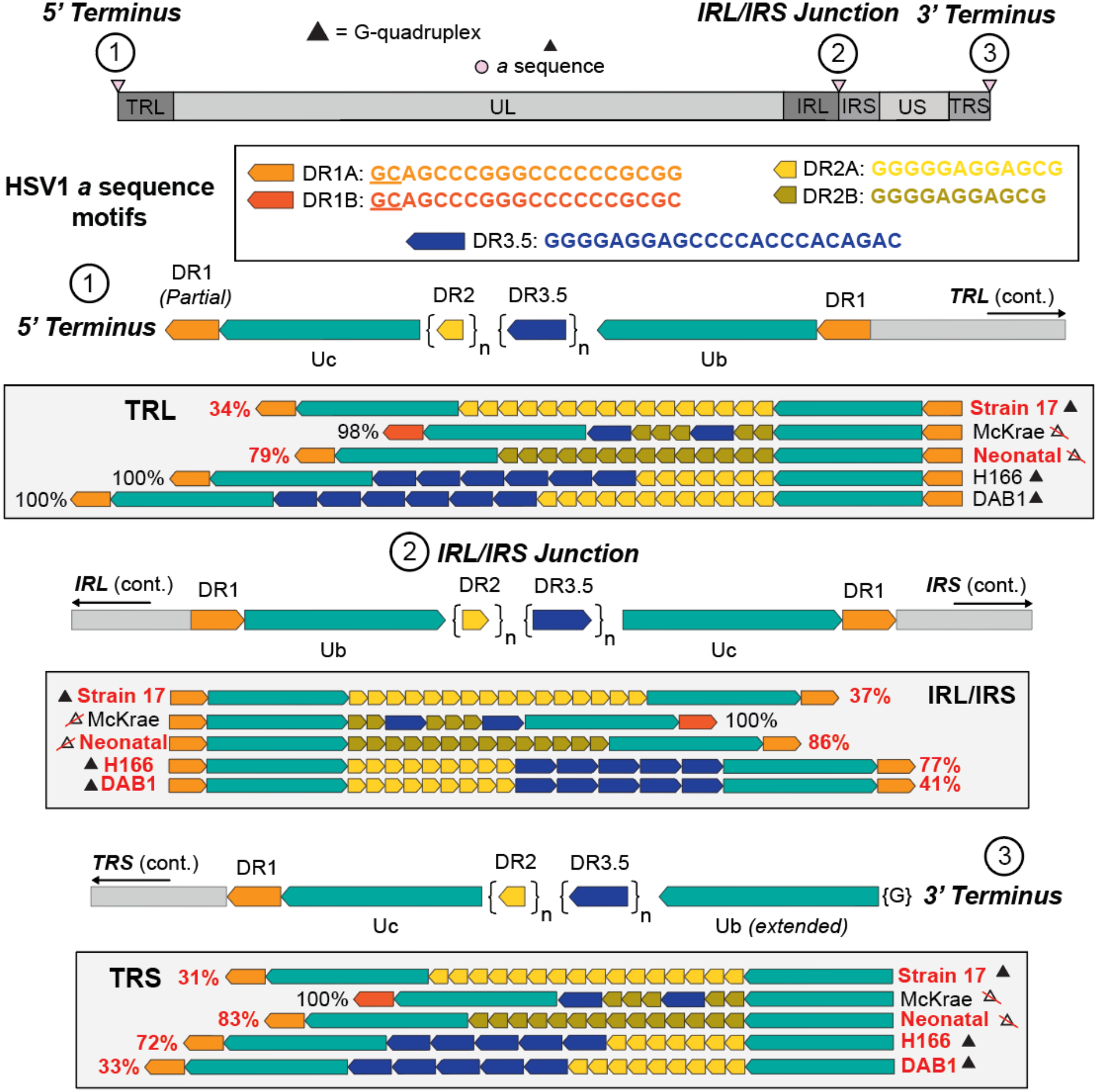
*A* sequence variation patterns. (Top) Schematic of the HSV-1 genome showing the three genomic locations of the a sequence: (1) the 5′ terminus, within TRL; (2) the IRL/IRS junction; and (3) the 3′ terminus, within TRS. The motif key gives the two versions of Direct Repeat 1 (DR1A and DR1B), the two versions of Direct Repeat 2 (DR2A and DR2B) and Direct Repeat 3.5 (DR3.5); the underlined dinucleotide at the start of each DR1 sequence is the portion absent from the partial DR1 at the 5′ terminus. Each of the three locations is then shown as a structural schematic above a panel of consensus alleles. At the IRL/IRS junction the a sequence is arranged DR1-Ub-(DR2)n-(DR3.5)n-Uc-DR1; at both termini this arrangement is inverted, with Uc preceding the repeat array and Ub following it, the 5′ terminal copy beginning with only a partial DR1 and the 3′ terminal copy carrying an extended Ub and terminating in a single G residue. Braces denote arrays of variable copy number, and Ub and Uc are drawn in teal. (Panels) TRIDENT-derived consensus alleles for all five strains at each location, with each arrow representing one motif copy colored by motif version as given in the key; arrays are drawn in the orientation they occupy in the prototype genome, so that the 3′ terminal copies read right to left. Percentages give the proportion of reads supporting the consensus allele among reads carrying a single complete copy of the a sequence; values below 90%, and the names of the strains carrying them, are shown in red. Symbols follow the key defined in Fig. 4: a filled triangle beside a strain name indicates that the consensus allele of that instance contains an intact G-quadruplex-forming sequence and an open triangle struck through in red that it does not.

Our final repeat catalog proposes alternative motif definitions for several HSV-1 repeat loci, in each case revising definitions that had been established from Strain 17 alone. In RLR1 (CTRL1), previously described as a 17-bp repeating motif, de novo decomposition across five strains instead revealed three distinct motifs of 7, 8 and 10 bp (29). At USR2 (the XPR repeats), previously proposed as an 18-bp motif, our decompositions were consistent with a 9-bp motif present in five alternative versions encoding three versions of the X-Pro-Arg tripeptide (Fig. 6).

Within the a sequence, the 37-bp DR4 motif reported previously (30) was entirely absent; strains McKrae, H166 and DAB1 instead carried several copies of the 23-bp DR3.5 element alongside DR2, giving an architecture of DR1-Ub-DR2(n)-DR3.5(m)-Uc-DR1 at the IRL/IRS junction, with Ub and Uc inverted in the terminal copies (Fig. 7).

Using these revised motif definitions, repeat array sizes varied substantially between strains at several loci. ULR1 spanned 18 copies in McKrae to 64 in H166 and DAB1, the widest range of any locus; RSR2 ranged from 3 copies in Neonatal to 30 in Strain 17, the largest absolute length difference between two strains. Neonatal had also lost the ∼110-bp non-repetitive sequence that separates RSR1 from RSR2 in other strains, producing a fused RSR1/RSR2 locus in both IRS and TRS and reducing that strain to 26 distinct repeat-containing sites (Fig. 5).

### Strain-specific repeat architectures alter predicted CTCF-binding and G-quadruplex sites

Repeat architectural differences were found to have direct consequences on two classes of known functional motifs previously implicated in HSV-1 biology: CTCF-binding sites and G-quadruplex-forming sequences. Five of the repeat sets carry pentanucleotide CTCF-binding sub-motifs within their motifs; as a result, for these loci motif copy numbers were directly proportional to the number of available binding sites (32–34). In other cases, motif sequence degeneracy led to disruptions in CTCF-binding sub-motifs. In RLR1, Neonatal carried an alternative 10-bp motif (10B) that almost entirely replaced the 10A version found in the other four strains, and in which the CTCF-binding site was disrupted through a G>C substitution (Fig. 4). In RSR2, H166 and DAB1 carried an alternative 17-bp motif differing at two positions, one of which (C>A) disrupts one of the two CTCF-binding sub-motifs (Fig. 5). In contrast, an alternative RLR4 motif carried a G>T substitution that left the binding site intact (Fig. 4).

Conversely, G-quadruplex-forming sequences showed a dependence on motif configuration rather than on repeat length. The *un1* sequence at RLR1 was found to arise only in 10A-7A-10A triplets followed by an additional motif of either version, and was consequently present across most of the array in Strain 17, only in short segments in Neonatal (TRL only), H166 and DAB1, and entirely absent from the McKrae consensus allele (Fig. 4). The un2 sequence at RSR2 requires at least three copies of the 17-bp motif and was present in all five strains (Fig. 5). The un3 sequence within the a sequence emerges only from three consecutive DR2A motifs, making it ubiquitous in Strain 17, present in short segments in H166 and DAB1, and absent from McKrae and Neonatal (Fig. 7). At ULR1, the gp054b sequence arises from a 6A/6B motif followed by three consecutive 6A motifs, a configuration observed only in Strain 17, H166 and DAB1 (Fig. 6). Notably, the two 6-bp ULR1 motifs are synonymous: UL36 is encoded on the complementary strand, where both motifs specify Pro-Gln, so these configurations differ at the nucleotide level while leaving the encoded protein sequence unchanged.

### Within-sample diversity varies by locus, by strain, and between the two copies of RLR1

Within-sample diversity differed markedly across strains, with repeat minor variants typically differing from the consensus allele by copy number but retaining repeat compositions and overall patterns. McKrae was the most heterogeneous strain, with 13 loci at which the consensus allele accounted for less than 90% of the sample; Neonatal was the most stable, with consensus alleles conserved at 21 of its 26 regions. At RSR1, McKrae consensus alleles accounted for only 13–14% of the sample, the lowest value observed at any locus in any strain, with 13 minor variants spanning 10–23 copies of the 16-bp motif. At USR1, consensus alleles accounted for 33–40% of the McKrae, H166 and DAB1 samples, with 5–9 minor variants each, consistent with earlier reports that this locus is the most copy number-unstable in US (18). Strain 17 carried an RSR2 minor variant at ∼7% of its sample with 61 copies (1,037 bp) of the 17-bp motif.

Read-level analysis of the a sequence revealed variants carrying multiple copies of the entire a sequence, as well as variants retaining a single DR1 motif but otherwise lacking an a sequence. Both classes were found exclusively at the IRL/IRS junction in all five strains; every read spanning the TRL or TRS instance carried exactly one copy. Between 22% and 43% of junction reads carried more than one complete copy, up to a maximum of ten copies in McKrae, although a single copy remained the most common genotype in all five strains. Restricting analysis to single-copy reads, McKrae was the most homogeneous (consensus alleles accounting for 98–100%) and Strain 17 the most heterogeneous (31–37%).

Structural repeat sets were largely symmetric between their two instances, with the exception of RLR1. At this locus, consensus alleles diverged between its TRL and IRL instances in all five strains, and in every strain except Neonatal the number and frequency of minor variants also differed between instances. The direction of the asymmetry was not consistent across strains: in Strain 17 and McKrae, TRL consensus alleles accounted for 92–100% of their samples while IRL consensus alleles accounted for only 45–57%, whereas in H166 and DAB1 the IRL consensus allele was free of minor variants and the TRL consensus allele accounted for 85–88%. Neonatal was the only strain in which both instances were free of minor variants, although its TRL and IRL consensus alleles still differed in length.

### Repeat-based variation between two phenotypically distinct strains

Strains H166 and DAB1 were previously reported to differ phenotypically despite being 99.8% identical at the nucleotide level by Illumina whole-genome sequencing, excluding TRL and TRS (28). In a murine footpad model H166 was virulent (87% mortality) while DAB1 was attenuated (37% mortality), and in Vero cells H166 formed intermediate, non-syncytial plaques (mean area 0.34 mm²) against 0.09 mm² for DAB1.

Alignment of the final genome sequences generated here showed 100% identity in non-repetitive regions. Repeat architectures were likewise highly conserved, but consensus alleles differed at 5 of the 28 repeat regions. At ULR1, consensus alleles for both strains showed identical copy numbers; however, the H166 consensus allele contained an uninterrupted stretch of ten 6A repeats, which in DAB1 was interrupted by a single 6B repeat (Fig. 6). At the IRL instance of RLR1, the H166 consensus allele carried three fewer copies each of the 10A and 7A motifs than DAB1 (Fig. 4). At both instances of RLR6, DAB1 carried one additional motif copy (Fig. 4). At the TRL instance of the a sequence, DAB1 carried five additional DR2A copies and one fewer DR3.5 copy relative to H166, from single-read consensus alleles in both strains (Fig. 7).

The two strains also differed in within-sample diversity. DAB1 was more diverse than H166 at the IRL instance of RLR6 (65% vs 98% consensus), at both instances of RSR1 (46–48% vs 75–80%), and at the IRL/IRS junction and TRS instances of the *a* sequence (41% vs 77% and 33% vs 72%, respectively).

## Discussion

In this study, we performed comprehensive, genome-wide characterizations of tandem repeat loci across five HSV-1 strains using TRIDENT, a computational tool that harnesses profile HMMs for high-throughput reconstructions of tandem repeat population structures existing within a DNA sample. We also demonstrated that long-read sequencing workflows can be adapted to facilitate T2T (in this case, “Terminus-to-Terminus”) *de novo* assembly of HSV-1 genomes using existing assemblers, providing the methodological foundation for routine generation of complete, repeat-resolved HSV-1 references. In addition to enabling us to revise the existing catalog of HSV-1 tandem repeat loci, these combined approaches revealed extensive repeat-based variation both between viral strains and within individual samples, highlighting these regions as potentially important contributors to HSV-1 phenotypic diversity.

In our revised catalog of HSV-1 tandem repeat loci, we included 28 genomic locations in the HSV-1 genome harboring tandem repeats. While many of these loci were identified in prior studies, here we include two previously unrecognized repeat sets, RLR3.5 and RSR2.5, located in TRL/IRL and IRS/TRS respectively, which collectively account for 4 of the 28 genomic locations included in our revised catalog (18, 30, 31, 35). Importantly, the identification of RLR3.5 was facilitated by the fact that this locus was greatly expanded in strains H166 and DAB1, highlighting the importance of expanding datasets beyond classic reference strains (e.g., Strain 17, McKrae) when cataloging HSV-1 tandem repeat diversity. A similar case was observed for Neonatal, in which the non-repetitive sequence separating the RSR1 and RSR2 tandem repeat sets was lost, leading to a combined RSR1/RSR2 locus and resulting in only 26 distinct genomic sites harboring tandem repeats. In light of the apparent plasticity of HSV-1 tandem repeat loci, we emphasize that our revised catalog is not meant to be definitive; rather, we expect that expanding these analyses to more strains will yield additional repeat loci, along with new alternative motifs and repeat configurations for previously cataloged repeat sets. In line with this concept, although we excluded the previously cataloged RLR5 because its fully degenerate repeats showed no copy number variation in any of the five strains analyzed, precluding assignment of a canonical motif, we do not discount the possibility that this locus could exhibit repeat-based variation in other strains of HSV-1 (29).

The *a* sequence provides perhaps the clearest example of this. The 37-bp DR4 motif, a standard feature of published a sequence descriptions, was absent from all five strains. In its place, strains McKrae, H166 and DAB1 exhibited the previously described DR3.5 motif, which past studies have treated as an accessory element rather than a staple component of the HSV-1 a sequence. Read-level analysis further revealed reads carrying multiple complete copies of the a sequence (i.e., copy number variants), as well as reads retaining a lone DR1 with no intervening a sequence (i.e., deletion variants), both of which were recovered exclusively at the IRL/IRS junction. Similar multi-copy reads have been reported at the genomic junctions of human cytomegalovirus (36) and, in our own work, in Marek’s disease virus (37), where they have been attributed to concatemeric intermediates or circularized genomes rather than to genuine duplication. Their absence from the termini here is consistent with that interpretation, though we cannot exclude that such reads may be lost to aligner soft-clipping at the reference ends; their apparent absence should therefore not be taken as evidence that they do not occur.

Compared to traditional repeat-genotyping tools, TRIDENT offers capabilities that go beyond estimating repeat consensus alleles (38). Most notably, by performing read-level analyses, TRIDENT detects and characterizes tandem repeat variants within a DNA sample and estimates their relative frequencies (39). Because it was designed without inherent assumptions of ploidy, it is applicable to polyploid and non-diploid organisms, and to samples of unknown composition, giving it a broader scope than methods that require the number of alleles to be specified in advance. In addition to the graphical visualizations of complex repeat patterns generated by other tools (e.g., TRVZ), TRIDENT provides exhaustive tabular output for all reads analyzed, including read IDs, repeat subsequences, flanking sequences, and motif counts for every read (8). This output can then be harnessed for downstream analyses, facilitating the incorporation of TRIDENT into automated pipelines. By generating a quality score derived from the HMM Viterbi path, TRIDENT also allows users to assess the accuracy of their tandem repeat catalogs directly (40). Finally, TRIDENT’s polishing mode substitutes consensus alleles back into a draft assembly, which in this study raised locus-level agreement between the near-identical strains H166 and DAB1 from 16 to 23 of 28 regions and independently recovered a 48-bp and a 120-bp assembly error from the reads. Repeat-aware polishing is therefore not a cosmetic final step but a prerequisite for comparative analyses at these loci. Future work includes automating the repeat motif discovery and decomposition process to make TRIDENT catalog-free, in addition to benchmarking TRIDENT for detection of low-frequency variants in other systems with inherent genomic diversity, such as tumors (41).

To date, RLR6 remains the only HSV-1 tandem repeat locus where the impact of variation on function is at least partially understood, with lower copy numbers reportedly leading to nuclear localization and delayed viral egress in certain cell types (42). Conversely, other repeat sets, particularly those found in intergenic and non-coding regions, entirely lack targeted functional studies, leaving their potential role to be inferred only from nearby genomic features. To further highlight this point, of the five HSV-1 tandem repeat sets carrying CTCF-binding sub-motifs, only RLR1, RLR4 and RSR1 have been experimentally assessed for insulator activity, and they remain the only CTCF-binding loci with clear functional models (33, 43). While previous studies have suggested that variation in the number of CTCF-binding motifs could impact CTCF-binding efficiency, the extent and nature of this relationship remains unexplored (44). Similarly, although a handful of HSV-1 tandem repeat loci have been confirmed to contain G-quadruplex-forming sequences, the role of these secondary structures in HSV-1 biology is still speculative at best.

Despite our limited ability to establish definitive links between tandem repeat variation and specific HSV-1 phenotypes, our analyses nevertheless yielded several novel insights into HSV-1 genome structure and biology. One notable example is our discovery of extensive asymmetry between the TRL and IRL instances of RLR1, with consensus alleles diverging in all five sequenced strains and the number and frequency of minor variants differing between instances in four of the five. Interestingly, this asymmetry underlies the fact that, due to their proximity to UL, each RLR1 instance is located in a distinct genomic neighborhood, with the IRL instance being located near lytic genes (e.g., UL54/ICP27), and the TRL instance being located near structural genes (e.g., UL1/gL). As such, RLR1 asymmetry could be explained by the TRL and IRL instances carrying out distinct functions or requiring different levels of CTCF-binding efficiency. The possibility that sequence asymmetry between TRL/IRL and IRS/TRS not only exists but potentially carries functional significance has major implications for existing short-read sequencing workflows, where TRL and TRS are always assumed to be identical and reconstructed by reverse-complementing IRL and IRS, respectively. Another notable finding pertains to the presence of highly distinct tandem repeat patterns emerging at the nucleotide level in ULR1, despite the fact that both versions of the 6-bp repeating motif encode Pro-Gln. One possible explanation for this phenomenon stems from our discovery of G-quadruplex-forming sequences only emerging in the presence of specific repeat motif configurations, with distinct configurations diverging in the number of G-quadruplex-forming sites and potentially contributing to phenotypic differences across strains. We also found that levels of within-sample diversity can be generalized in certain strains. Most notably, Neonatal carried a consensus allele above 90% at 21 of its 26 tandem repeat regions, making it by far the most stable strain of the five analyzed. In contrast, McKrae exhibited 13 repeat loci where consensus alleles accounted for less than 90% of viral genomes present in the sample, making it the most heterogeneous strain overall.

In the present study, we included H166 and DAB1, two HSV-1 strains previously reported to exhibit distinct phenotypes in mice and in cell culture despite having nearly identical short-read assemblies (28). While our final genome sequences for H166 and DAB1 were completely identical in non-repetitive regions, we were able to resolve repeat-based differences across a handful of tandem repeat loci. At the consensus level, these differences were relatively minor, being limited to small differences in copy number and composition. Alternatively, in a subset of tandem repeat loci, H166 and DAB1 showed considerable differences in the levels of within-sample diversity (e.g., fraction of sample represented by consensus alleles, number of minor variants). The possibility that minor differences in repeat architectures and/or repeat population structures could be acting as major drivers of phenotypic diversity in HSV-1 is an intriguing one; however, additional studies involving similar strain “close pairs” are needed before any generalizable trends can be established.

While the methods demonstrated in the present study substantially extend what can be resolved in the HSV-1 genome, our study still suffers from a number of limitations. First, in some tandem repeat loci, repeat motifs were found to differ only by the length of a homopolymer stretch (e.g., CTTT vs. CTTTTT). Although the identification of these “homopolymeric” tandem repeats was greatly facilitated by TRIDENT, PacBio HiFi reads are known to exhibit high rates of stutter error in homopolymer stretches, making it impossible to reliably distinguish true homopolymeric repeat occurrences from sequencing artifacts. These stutter errors can also manifest in tandem repeats with shorter motif sizes (< 6-bp), leading to similar confounding (45, 46). In the short term, this issue could be mitigated by performing hybrid assembly with Element short reads, which have significantly reduced error rates in homopolymer and tandem repeat regions; however, this would only improve the accuracy of repeat consensus alleles (47). Another alternative is to implement newer subread consensus callers such as DeepConsensus, which have been shown to reduce PacBio HiFi read error rates from subsequence misalignment by 42-59% (48). Second, most HSV-1 tandem repeat loci exhibit highly ambiguous tandem repeat boundaries due to the presence of partial motif copies in flank sequences. This phenomenon, known as the parsing problem, greatly complicates establishing canonical repeating motifs, and it has often led to inconsistencies across studies (e.g., USR2 repeats being described as XPR, RXP, and PRX by different groups) (49–52). To resolve conflicting characterizations, here we prioritized repeat frames that minimized differences in flanking sequences across strains. Additionally, in some cases, differences across strains facilitated defining canonical repeat motifs that diverged from past characterizations (e.g., RSR1/RSR2 fusion event in Neonatal removing ambiguous flanks). Third, although our specialized de novo assembly workflow was able to generate genome-scale, gapless contigs for three of the five sequenced strains (Strain 17, McKrae, Neonatal), two of the strains still resulted in misassembled contigs requiring manual curation (H166, DAB1). Nevertheless, it is important to note that these strains were sequenced using an older Sequel I platform, which resulted in lower sequencing depth and lower rates of junction-spanning reads due to shorter read lengths on average. As such, it is unlikely that this issue will represent a significant obstacle in the near future, especially as higher-yield systems like the PacBio Revio become available. Finally, and more broadly, both the detection of genome isomers and the characterization of junction-spanning structures depended here on aligning reads to a single linear reference, an approach with known limitations (53). Crucially, reads spanning a terminus, supporting a rearrangement, or carrying additional copies of the *a* sequence are liable to be clipped or discarded before any repeat analysis begins. Alignment-free and graph-based approaches, which represent a genome as a set of alternative paths rather than one linear sequence, offer a more natural framework for these questions (54), and coupling read-level repeat decomposition to such representations is likely to address many of the aforementioned issues. With this in mind, our specialized *de novo* assembly workflow together with TRIDENT represent major steps towards bringing herpesvirus genomics in line with other fields, and towards the goal of making fully resolved, population-scale herpesvirus genomics a routine practice.

## Materials and Methods

### TRIDENT

TRIDENT v1.0 takes as input a reference FASTA, a BAM file of aligned reads, and a TSV file of repeat motifs and locus coordinates. For each locus it extracts the first N nucleotides of each flanking region (default N = 50 bp) from the reference and aligns both flanks against every read mapping to that locus. Repeat-containing subsequences are retained where flank alignments exceed a minimum normalized score (default 0.75; normalized score = 1 − edit distance / flank length) and extend at least 20 bp past each repeat boundary; the --anchor-left and --anchor-right flags allow additional minimum-overlap coordinates, used here to distinguish loci duplicated between TRL and IRL and between IRS and TRS. For a locus at or near a terminus, reads starting or ending within 10 bp of the terminal position are retained instead, with flank-alignment and overlap requirements dropped for the terminal flank. Retained subsequences are decoded by a locus-specific profile HMM built from the supplied motifs, and a Viterbi algorithm returns the maximum-likelihood motif pattern for each read together with a quality score, defined as the percentage of path positions that are matches among all match, mismatch, insertion and deletion events. Identical patterns are grouped across reads; those with a raw frequency of at least 2% are reported as variants, and reported frequencies are expressed relative to the total number of reads assigned to reported variants. For each locus TRIDENT also reports diversity as Hill numbers of order 1, equivalent to the exponential of Shannon entropy, computed over the motif composition of the consensus allele (effective number of motifs) and over the read frequencies of reported variants (effective number of alleles). In polishing mode, the consensus allele at each locus is substituted into the reference to produce a repeat-corrected genome sequence. All other parameters were left at default.

### TRIDENT benchmarking

Accuracy was benchmarked against three synthetic read mixtures of known composition and two experimentally characterized loci. Each mixture pooled three or four haplotypes differing in repeat copy number, motif arrangement, or both, each comprising a repeat array flanked by 5,000 bp of randomly generated non-repetitive sequence. Subreads were simulated with pbsim3 v3.0.5 (ERRHMM-SEQUEL error model, 5-kb mean read length, 10 passes per ZMW), consensus reads were called with ccs v8.0.1 (minimum read quality 0.99, minimum three passes per ZMW), and reads were pooled at the target proportions to approximately 2,100 reads per mixture, each retaining its haplotype of origin in its name. Output was scored by read assignment correctness (RAC, the percentage of retained reads assigned to the haplotype from which they were simulated), cross-allele contamination count (CAC, the number of reads assigned to a true allele other than their own, excluding reads forming artifact patterns) and maximum frequency error (MFE, the largest absolute difference between a reported allele frequency and that allele’s actual share of retained reads, in percentage points). Experimental validation used PacBio HiFi data from Marek’s disease virus strain CVI988/Rispens (GenBank PV035744.1) at the 132-bp repeats and the Meq proline-rich repeat region, both with manually curated population structures (37), compared by linear regression of copy number distributions (R²) and by MFE. Computational performance was measured on an Apple M1 processor (8-core CPU: 4 performance, 4 efficiency; 16 GB unified memory; macOS 15.5), using a fixed 1,000-bp target sequence of 200 tandem pentanucleotide copies run against five motif sets of increasing total length (5–2,000 bp), five BAM files of simulated reads spanning coverages of 500–20,000x generated as above, and a complete 28-locus run on Strain 17 with thread count varied from 1 to 8.

### Viral culture and DNA isolation

Viral nucleocapsid DNA was isolated according to previously published protocols (55, 56). Briefly, Vero cells (ATCC CCL-81; African green monkey kidney) were infected at a high multiplicity of infection (MOI = 10) and harvested at full cytopathic effect. After disruption of host cell membranes via Freon extraction, viral capsids were purified by ultracentrifugation. After lysis of capsids, the released viral nucleocapsid DNA was extracted using phenol-chloroform and ethanol precipitation. Qubit fluorimetry was used to estimate the total DNA yield, and qPCR for the HSV gene encoding UL27 (gB) (57) was used to estimate viral genome copy number.

### DNA library preparation and sequencing

Indexed templates were prepared using the SMRTbell Prep Kit 3.0 according to the manufacturer’s protocol (Pacific Biosciences of California, Inc; hereafter PacBio). Templates were pooled and bound to polymerase using the Sequel II Binding Kit 2.0 (PacBio). Templates were sequenced with a 30-hour movie time on a Sequel IIe using a Sequel II Sequencing Plate 2.0 (PacBio).

### Terminus-to-terminus assembly workflow

HSV-1-specific reads were identified in raw FASTQ files using Kraken2 v2.17.1 with default settings (58). To obtain a working reference, PacBio HiFi reads from Strain 17 were mapped to a strain-matched Illumina reference (GenBank JN555585.1) using minimap2 v2.31, followed by manual variant calling and polishing in Geneious Prime v2026.0.2 as described previously (59, 60, 37). Reads from all five strains were then competitively mapped with pbmm2 v26.1.99 (--preset HIFI, -N 1) against a multi-FASTA containing all four genome isomers of this reference, generated manually in Geneious Prime; reads supporting Inverted Long (IL), Inverted Short (IS) or Inverted Long and Short (ILS) isomers were counted and excluded. Remaining reads were mapped to the working reference in prototype (P) orientation using minimap2. Custom scripts extracted and subsampled four sets of junction-spanning reads (spanning 5′ terminus–TRL–UL, UL–IRL–IRS, IRL–IRS–US and US–TRS–3′ terminus) and two sets of backbone reads (UL, US) to approximately 30x genome-wide coverage. Terminal junction-spanning reads were orientation-normalized to the reference and given a 200–1,000 bp artificial tag at the terminal end. For strains with too few junction-spanning reads in one or more sets, random subsampling to approximately 30x was performed instead using seqkit v2.13.0 with default settings and no further modification (61). Subsampled reads were concatenated and assembled with hifiasm v0.16.0 (-l 3, aggressive purging of contained and overlapping haplotigs) (62). Unitig GFA files for the resulting assemblies were visualized in Bandage v0.8.1 to confirm assembly graph linearity (63), and contigs were aligned to the working reference with MAFFT v7.526 and inspected in Geneious Prime, where misassemblies were manually resolved (64). After removal of terminal tags, reads were remapped to each draft genome with minimap2 for polishing. In non-repetitive regions, variants were called by inspecting BAM files in IGV v2.13.3 and identifying positions with more than 50% disagreement with the reference (65). Draft assemblies were then manually modified in Geneious Prime.

### Phylogenetic analyses

A total of 63 previously published HSV-1 genomes were retrieved from GenBank, selected to represent the breadth of sequenced isolates: clinical isolates from Kenya, Japan, Korea and China (66), German clinical isolates (67), laboratory strains from the Dix collection including a transmission pair (28), and classic reference and geographically diverse comparator strains. These were combined with the draft long-read assemblies of the five strains sequenced in this study (total = 68). Pairwise distances were estimated alignment-free using Mash (68) as implemented in SplitsTree6 v6.8.0 (69), with a k-mer size of 15, a sketch size of 10,000 and a hash seed of 42. A phylogenetic network was then inferred from the resulting distance matrix using the Neighbor-Net method (70), yielding 130 splits.

### Manual *de novo* repeat decompositions and draft repeat catalog

Following polishing of non-repetitive regions, draft assemblies were aligned with MAFFT. The resulting alignment was visualized in Geneious Prime to perform manual de novo decompositions of previously cataloged HSV-1 tandem repeat loci, defining an initial set of repeat motifs and coordinates for each locus together with their flanking sequences. Additional genomic regions showing evidence of repeat-based variation in the newly sequenced strains were identified by running Tandem Repeats Finder v4.09 (71) on each draft assembly individually, together with manual inspection of read alignments in IGV and of the whole-genome alignment. Tandem Repeats Finder was run with default parameters: match, mismatch and indel weights of 2, 7 and 7; match probability (PM) 80; indel probability (PI) 10; minimum alignment score to report a repeat 50; and maximum period size 500. Repeat regions were included in a draft catalog of HSV-1 tandem repeat loci if they showed period-sized indels in at least one strain relative to the others, or within-sample copy number variation (71). Previously cataloged HSV-1 tandem repeat loci that did not meet these criteria were removed from the draft catalog and excluded from further analyses. Repeat motifs and genomic coordinates for each locus were compiled into a TSV file and used as input for downstream repeat analyses.

## Acknowledgements

We thank members of the Szpara and Bankevich labs for helpful feedback and discussion. We appreciate the contributions of DNA preparation by C. Bowen, H. Passetti, J. Krapohl, and S. Dweikat, and library preparation and PacBio Sequel services from C. Praul and D. Hannon of the Penn State Huck Institutes Genomics Core Facility (RRID:SCR_023645). This research was supported by NIH grants R01AI163217 and R01AI132692.

## Data & Code Availability

All relevant data are within the manuscript and its Supporting information files. Viral genomes have been deposited to GenBank (accessions pending). Additional data related to this manuscript (e.g. alignment files) have been deposited at the public repository Scholarsphere. TRIDENT code is available at https://github.com/aortigas-science/TRIDENT.

CRediT (Contributor Roles Taxonomy; https://credit.niso.org/contributor-roles-defined/)

Conceptualization – AOV, MLS, AB

Data curation – AOV, DWR, AB Formal analysis – AOV

Funding acquisition – MLS, AB

Investigation – AOV, MLS, AB

Methodology – AOV, MLS, AB

Project administration – MLS, AB

Resources – CDB, DWR, MLS, AB

Software – AOV, AB, DWR

Supervision – MLS, AB

Validation – AOV, MLS, AB

Visualization – AOV, MLS, AB

Writing – AOV

Writing – review & editing – AOV, MLS, AB

## Notes

### Competing Interest Statement

The authors have declared no competing interest.

